# Higher-order information in brain functional connectivity and its association with cognitive state and adolescent development

**DOI:** 10.64898/2026.12.15.774242

**Authors:** Thomas F. Varley, Nicholas Allgaier, Matthew Albaugh, Anthony Barrows, Bader Chaarani, Alexandra Potter, Gwenyth Roundy, Hugh Garavan

## Abstract

Understanding how the structure of brain activity changes during adolescence promises to provide key insights into the emergence of complex cognition. While considerable work in computational and cognitive neuroscience has gone into modeling these changes, existing approaches based on functional connectivity networks and manifold learning fail to capture the structure of higher-order, multipartite interactions between sets of three or more brain regions (known as “synergistic” information). We hypothesized that adolescent development would be associated with changes in the distribution of synergistic information over the cortex, and that states of rest and task would show differential expression of synergistic interactions. Using a simulated annealing analysis to find maximally synergistic collections of brain regions, and applying it to the Adolescent Brain Cognitive Development^SM^ Study (ABCD Study^®^) fMRI data, we explored how synergistic information changed over time and in different cognitive states. We find that adolescent development is associated with global changes in the distribution of synergistic information during both rest and task: from ages 9 to 16, the intensity of synergistic information falls during rest, while synergistic information generally increases during tasks over the years. Synergistic information is globally enhanced during task states relative to rest. By analyzing the gradients of the O-information (a statistical measure of higher-order structure in multivariate data), we find that highly synergistic subsystems are typically organized around a few “keystone” regions, which vary by age and task, and with the rest state associated with a wider set of regions relative to task. These results demonstrate that studying higher-order information in the brain can reveal insights into both development and cognition.

## 1 Introduction

A unique feature of the human species is the long time scale of our development [1]. Human development takes about twice as long as our nearest evolutionary cousins [2] and involves dramatic remodeling of both the body and the brain. This period of adolescence is particularly important for the emergence of higher-order cognitive capacities [3], so knowing how the brain builds these capabilities over the course of development may provide insights into the “wetware” foundations of complex cognitive processes [4]. Additionally, symptoms of mental health conditions often emerge during adolescence [5], making it a crucial window for understanding their etiology. Considerable work has already gone into understanding the process of neurodevelopment during adolescence using techniques from neuroimaging, which provide a real-time view into how patterns of brain activity change over time, and in states of rest and task [6]. A popular analytic framework used to study these connections is the functional connectivity network, which decomposes global brain activity into patterns of pairwise correlations that are represented as networks [7, 8]. Functional connectivity analyses have explored a wide range of developmental outcomes, including cognition and personality [9], environmental influences [10, 11], mental health issues such as depression [12, 13], obsessive compulsive disorder [14], anxiety [15], schizophrenia [16–18], and developmental differences like autism [19–21].

While the statistical network approach has been useful for studying development, it has recently been shown that bivariate functional connectivity networks only represent a small slice of the global structure of brain activity [22–24]. Crucially, functional connectivity networks are largely insensitive to higher-order interactions between sets of three or more variables (e.g. brain regions): if there is an irreducible dependency between three regions that cannot be compressed to a set of lower-order interactions, then the functional connectivity network model will fail to represent it. These genuine higher-order interactions are said to be synergistic and reflect emergent structure in the whole system that is not trivially reducible to the sum of its parts. At present, this vast space of multi-body interactions in the brain has gone largely unexplored due to limitations in available mathematical measures. Recent developments in multivariate information theory [25], however, are equipping scientists with novel tools that can reveal this “dark information” in the brain (and other complex systems) [26–28].

This small, but growing literature has found that higher-order, synergistic information appears to be related to important processes in cognition and neurodevelopment. A scaffold of synergistic interactions has been shown to emerge over the course of perinatal development in infants, and early expression of synergy has been associated with higher cognitive performance later in life [29]. Loss of consciousness is correlated with loss of synergistic information, both in cases of anesthesia and traumatic brain injury [30, 31]. The distribution of synergistic interactions in the brain changes over the course of adult aging [32, 33], and alterations have been found in autism-spectrum disorder [18] and neurodegeneration [34].

One specific area that has gone unexplored is the relationship between synergistic brain activity and task performance. The studies described above generally examine fairly extreme changes in brain function and structure (TBI, multi-decadal aging trajectories) and it is unknown whether synergy might reflect more subtle differences in cognitive state, such as the distinction between rest and task. In artificial systems such as neural networks and LLMs, the presence of synergistic information has been shown to be important for performance [35–37], but whether this is the case for humans is unclear. We hypothesized, based on the computational results, that synergistic information would be increased during task performance, relative to rest.

Here, we used data from the Adolescent Brain Cognitive Development Study (ABCD Study), which collects longitudinal brain imaging and behavioral data from a large cohort of adolescents over the course of their development [6]. This dataset allows us to explore two under-studied areas simultaneously: rest/task state differences and adolescent brain development. A practical problem with any study of multipartite interactions in high-dimensional data is the combinatorial size of the space of possible subsystems: for example, given 333 regions in the commonly applied Gordon parcellation [38] there are *≈* 4 *×* 10^18^ possible sets of ten regions, far too many to analyze by brute force. Instead, we followed recent prior work [22, 29, 39] and used a simulated annealing optimization algorithm to extract the optimally synergistic set of brain regions at multiple scales. This allowed us to extract the scaffold of overlapping higher-order structures and describe patterns of change.

## 2 Materials and methods

### 2.1 ABCD Study

#### 2.1.1 Data Collection and Pre-Processing

The ABCD Study is a multi-site, longitudinal research project that collects neuroimaging data and extensive phenotyping from young adults in the United States [40]. Participants were enrolled between ages 9-10, and undergo neuroimaging every other year. All study procedures were approved by a central Institutional Review Board at the University of California, San Diego. Data from baseline, 2-, 4-, and 6-year follow-up points from the 6.0 annual release [41] were included in this study. Image acquisition and pre-processing procedures are described in detail elsewhere [6, 42]. In brief, task-based fMRI scans were acquired on 3T Siemens, Philips, and GE scanners using a multiband EPI sequence (2.4 mm isotropic resolution, TR/TE = 800/30 ms, flip angle = 52^°^, matrix = 90 × 90, 60 slices, FOV = 216 × 216 mm, with task order randomized across participants. Centralized quality control and preprocessing were performed by the ABCD Data Analysis, Informatics, & Resource Center [42], including neuroradiological review for incidental findings and automated/manual screening for protocol compliance, artifacts, motion, and file corruption. Preprocessing comprised rigid-body head motion correction, correction for B0 inhomogeneities and gradient nonlinearities, 2.4 mm isotropic resampling, registration to the T1w image, removal of initial frames for T1 equilibration, and voxel-wise mean normalization. Motion parameters were band-stop filtered to remove respiratory artifacts before computing framewise displacement (FD), and frames with FD ¿ 0.9 mm were censored. Finally, preprocessed time series were projected into 333 cortical ROIs using the Gordon atlas [43]. Participants were included if they had two fMRI runs per task, cortical vertex data available at the time of analysis, at least 200 degrees of freedom over the two scan runs, had mean FD ¡ 0.9 mm for both runs, and met task-specific performance criteria (as described in [44]). Each scan was assigned the participant’s age at the time of imaging and rounded to whole years. Scans were then pooled into one-year bins from 9 to 16, so a participant scanned at several visits could contribute to more than one bin.

To explore possible convergence between age-related changes to in-scanner head motion, we examined group-level frame-wise displacement for each imaging paradigm. Specifically we aggregated mean frame-wise displacement values for the three fMRI tasks plus resting-state data included in this work by selecting the median value for each integer age from within each paradigm. These values are presented in Supplementary Fig. S1.

#### 2.1.2 fMRI Tasks

##### Emotional N-Back Task

The EN-Back working memory task [45] is a block-design task in which participants are presented with images and asked to indicate whether they match a target image. In the 0-back (low) working memory condition, participants decide if each stimulus in a serial stream of images is the same as a single target image presented at the start of the trial. In the 2-back (high) working memory condition, participants indicate whether each stimulus image in the serial stream matches the one presented two images prior.

##### Stop Signal Task

The Stop Signal Task (SST) [46] is a two-choice decision task consisting of “Go” trials, where left- and right-facing arrows appear on a screen, and “Stop” trials, where these Go arrows are initially presented for a short duration (the stop-signal delay (SSD)), and subsequently replaced by an upward-facing arrow (the stop signal). Participants are asked to respond to Go signals as quickly as possible using corresponding left/right response buttons, except when the Stop signal appears, in which case the participant is asked to inhibit their response altogether. Each imaging run includes 150 Go trials and 30 Stop trials.

##### Monetary Incentive Delay Task

The Monetary Incentive Delay (MID) task [47] is designed to assess the anticipation and receipt of rewards and losses. Each trial begins with an incentive cue (Win $.20 or $5, Lose $.20 or $5, or no win/loss), and includes a target stimulus, to which participants must respond sufficiently quickly. Feedback is then presented on the screen to indicate, if the participant responded successfully, that they won or avoided losing the incentive amount. Each run consists of 50 trials, and the target presentation duration is varied such that the participant achieves approximately 60% successful responses. Participants receive the money they earn during the task, and are given at least $1.

##### Aggregate task condition

In addition to the three specific tasks, we constructed an aggregate task covariance matrix by averaging the covariance matrices for each task. This was done separately for every age.

### 2.2 Multivariate information theory inference

The basic measure of multivariate dependence is the total correlation, introduced by Watanabe in 1960 [48]. Formally:

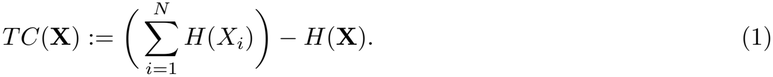

The total correlation can be understood as measuring the degree to which **X** deviates from global independence.

The O-information (Ω(**X**)) was introduced by Rosas et al. [27] as a measure of whether a multivariate system was dominated by higher-order synergies or redundancies. If Ω(**X**) *>* 0, then the statistical structure of **X** is dominated by redundant information copied over many elements (e.g. synchrony). In contrast, if Ω(**X**) *<* 0, then the structure of **X** is dominated by synergistic information encoded in the joint state of multiple elements that can only be learned when all elements are observed simultaneously. A number of different, mathematically equivalent definitions of the O-information have been derived, but for simplicity, we use the form derived in [22] and later explored in [49].

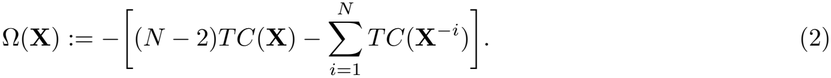

where **X**^*−i*^ = *{X*_1_, …, *X*_*i−*1_, *X*_*i*+1_, …, *X*_*N*_ *}*. We can gain some insight into the nature of redundancy and synergy by analyzing when Eq. 2 is positive or negative. If Ω(**X**) *>* 0, then 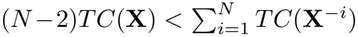 i.e. there is more deviation from independence in the parts (the leave-one-out marginals) than in *N −* 2 times the whole. In this case, information must be double counted over multiple subsets. In contrast, when Ω(**X**) *<* 0, then 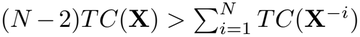, and there is more deviation from independence in (*N −* 2) times the whole than can be recovered from all *N* leave-one-out marginals. In this case the whole is greater than the sum of its parts.

Following prior work [22, 29], we leveraged Gaussian estimators of the multivariate information (for a review of different types of information estimators, see [25]). For a multivariate time series **X**(*t*), the total correlation can be expressed in terms of the standardized correlation matrix **R**_**X**_:

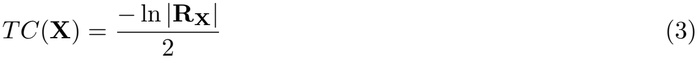

Here, the blood oxygen level-dependent (BOLD) time series were concatenated for all subjects in a given condition (e.g. rest vs. task) and z-scored. Since the Gaussian estimators of the total correlation are biased by the number of samples, we ensured that differences between conditions could not be explained by differences in the amount of data that was subsampled to the same number of frames (1,188,084 frames, corresponding to the smallest dataset). Since the Gaussian estimators depend only on the covariance matrix, and not on the temporal ordering of the frames, removing individual frames does not disrupt the estimation. **R**_**X**_ was then inferred from the z-scored time series.

#### 2.2.1 Simulated annealing to extract synergistic subsystems

As in [22, 29, 39], simulated annealing was also used to find the most synergistic subsets of brain regions of size 3, 4, …. Briefly, for a subsystem of size *k*, we initialized the algorithm with a random set of *k* brain regions and an initial temperature of 1. We then computed the negative O-information of the ensemble. For each iteration, an element in the selected set is randomly swapped with another element in the prospective set, and the negative O-information recomputed. The difference between them is ΔΩ(**X**^*k*^). If the new negative O-information is greater than the previous one, the swap is retained. If the new negative O-information is less than the previous one, the swap may be retained if the current temperature *t*_*c*_ is high enough: a random number *n* is drawn from a uniform distribution on the [0, 1] interval and if 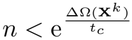, the swap is retained. The temperature is allowed to decay with each iteration, following 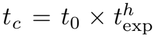, where *h* is the number of iterations. Once the temperature had reached its lowest value *t*_min_, or the system had converged, the simulation ended. The initial temperature was *t*_0_ = 1.0, the cooling rate was *t*_exp_ = 0.999, the minimum temperature was *t*_min_ = 10^*−*5^, and convergence was said to be achieved if the standard deviation of the last 100 iterations dropped below 10^*−*7^. The simulated annealing code is available from the Syntropy toolbox (https://github.com/thosvarley/syntropy).

For each value *k* on the range [3 … 30], we ran 1,100 parallel annealings, for each one saving the final, optimal negative O-information value and the final, optimal subsystem.

#### 2.2.2 Null model for region participation

Since the simulated annealing algorithm will always return a set of *k* elements, testing whether a given brain region was selected more often that what would occur by chance requires comparison with a null model. Our null model in this case was a maximum-entropy random sampling null: if each of the 1,100 annealings returned a set of *k* regions drawn uniformly at random from the 333-parcel Gordon atlas, then the probability of any given region appearing in any given ensemble would be *k/*333, and the number of times that region was selected would follow a binomial distribution, Binom(1100, *k/*333). For each region, we computed the probability of being selected at least as many times as observed under this null distribution (a one-sided binomial test), and corrected for multiple comparisons over all 333 regions using the Benjamini-Hochberg false discovery rate, with *α* = 0.01. Regions that survived correction were considered to be significantly enriched (unlikely to be appearing in the ensemble just by chance). For *k* = 9 (the size that reliably produced the most synergy-dominated subsystems), the expected number of selections under the null is approximately 30, and in practice, every significantly enriched region was selected at least 47 times.

### 2.3 Gradients of O-information

The result of the annealing analysis was a large set of subsystems for each size *k*. Prior work (e.g. [22]) counted how many times a given brain region appeared in an optimal ensemble. This heuristic is useful, but it fails to account for how each brain region participates in the synergistic configuration with all *k −* 1 other elements: e.g. does it add already-existing information redundantly, or does it illuminate previously-invisible synergies? To address this, for each brain region in each optimal ensemble of nine elements, we computed the first- and second-order gradients of the O-information [50, 51].

For a region *X*_*i*_, which participates in a subsystem **X**^*k*^, the first-order gradient is:

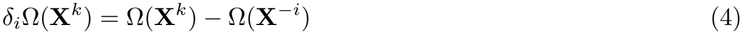

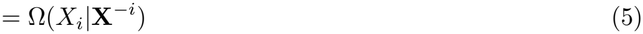

This presents a lower-order representation of how each element contributes to the true *k*-dimensional synergy by indicating whether its inclusion adds redundancy or reveals synergy. We also computed the second-order gradient, to construct a pairwise network, analogous to a functional-connectivity network, but which encodes information about the beyond-pairwise structure:

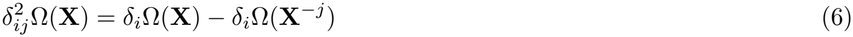

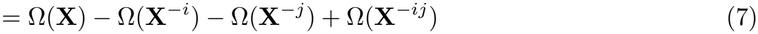

The key benefit of the second-order gradient is that it allows us to leverage the rich ecosystem of pairwise network science tools, while still encoding information about the beyond-pairwise, higher-order structure. The second-order gradient can be either positive (indicating that the pair of regions *X*_*i*_ and *X*_*j*_ interact redundantly in the context of the rest of the ensemble) or negative (indicating that they interact synergistically). To demonstrate this, we computed the local, weighted clustering coefficient [52] of each brain region during rest and task states, using the Networkx package. Since the weighted clustering coefficient requires non-negative weights, for this analysis we only retained the synergistic edges (i.e. those with 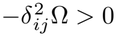).

#### 2.3.1 Keystone regions

For each ensemble, we defined the keystone region as the member with the largest first-order gradient of the negative O-information (i.e. the region whose removal would cause the largest loss of synergy). We defined the ensemble’s reliance on a keystone as the ratio between its first-order gradient and the total O-information: max_*i*_ *−*(*δ*_*i*_Ω)*/*Ω. For each condition and age, we then computed the Shannon entropy (in bits) of the distribution of keystone regions: the probability of each region being a keystone was estimated as the number of times that region was the keystone, divided by 1,100 (the number of annealing runs). Since the most and second-most critical members of an ensemble could be nearly tied, we also repeated these analyses, defining the keystones of each ensemble as every member whose removal would destroy more than 75% of the ensemble’s synergy. Similarly, for the second-order gradients, we computed the entropy of the distribution of strongest pairs in the same way. Rest and the aggregate task condition were compared across the eight ages with Wilcoxon signed-rank tests.

To track how the keystone regions changed over adolescence, we compared the distributions of keystone identities between ages using the Jensen-Shannon divergence (in bits). To test whether the keystone distributions changed progressively with age (rather than fluctuating randomly from year to year), we computed the Spearman correlation between the divergence of each pair of ages and their age difference, and compared it to a null distribution generated by randomly permuting the age labels 5,000 times. We also computed the divergence between the rest and task keystone distributions at each age. To estimate the uncertainty of this divergence, and of the keystone entropy at each age, we bootstrapped over annealing runs (resampling the 1,100 keystones of each state and age with replacement, 2,000 times). Since the naive Jensen-Shannon divergence estimator is biased upwards, we report bias-corrected estimates with basic bootstrap confidence intervals.

### 2.4 Mesulam hierarchy analysis

To relate the distribution of keystone regions to the large-scale organization of the cortex, we mapped each of the 333 Gordon parcels onto the four cortical zones described by Mesulam [53]: idiotypic (primary sensory and motor cortices), unimodal (modality-specific association cortices), heteromodal (multimodal association cortices), and paralimbic cortex. For each parcel, we computed the fraction of its voxels that belonged to each zone [54], and assigned that parcel to whichever zone accounted for the largest share. This resulted in 60 regions assigned to the idiotypic zone, 84 to the unimodal zone, 120 to the heteromodal, and 69 to the paralimbic zone.

For each state, we computed the keystone share of each region: the fraction of all optimal ensembles in which a given region was the keystone (aggregated over all ages). We then computed the fraction of all keystone roles held by each zone and tested whether the per-region keystone share differed between zones. Since parcels rarely fall entirely within a single zone, we also computed the Spearman correlation between the keystone share and the continuous fraction of each parcel in each zone. The same analyses were applied to the difference between task and rest. Finally, to track changes over adolescence, we computed the share of keystone roles held by each zone at each age, and its Spearman correlation with age.

Since the Mesulam zones are large, spatially contiguous areas, every test of association between the Mesulam zones and Gordon parcels was tested against a spatial-autocorrelation-preserving spin test null [55, 56] to control for inherent similarity between regions. The centroid of each Gordon parcel was computed on the fsaverage5 spherical surface, and the sphere was randomly rotated 10,000 times (with the right hemisphere receiving the mirror image of the left-hemisphere rotation). For each rotation, every original parcel location was reassigned to a rotated parcel using the Hungarian algorithm, so that every parcel was used exactly once [56]. The zone labels (and continuous zone fractions) were carried by the rotation, while the data remained fixed, and every statistic was recomputed for each rotation.

## 3 Results

### 3.1 Maximal synergy changes with age, maximal subset size increases

We began by performing the simulated annealing optimization on all five conditions (rest, aggregate task, N-back, MID, and SST), for subsystem sizes that ranged from 3-30 regions (for visualization, see Fig. 1, left column). There were clear differences in the trajectories of optimal synergy over the course of adolescence between rest and task conditions. In the rest condition, the intensity of optimal synergy dropped consistently from age nine down to age fourteen, after which it plateaued (Spearman’s *ρ* = *−*0.93, p=0.0009, Fig. 1 Middle column, top). In contrast, in the aggregate task condition, optimal synergy was lowest at nine and increased steadily until about age thirteen, where it plateaued. The individual tasks showed a similar general trajectory, with the lowest synergy appearing at age nine, and increasing to a plateau around age twelve or thirteen, although for the task conditions the monotonic association between age and optimal synergy did not reach significance (all p*>* 0.08). For all conditions, there was a consistent increase in the maximum possible synergy-dominated ensemble size (Fig. 1 Right column). In all cases, there was an essentially linear increase in the size of the zero crossing from age nine to sixteen (Spearman’s *ρ* between 0.90 and 0.99, all p*<* 0.003), although the rest condition had both a smaller initial maximum size and final maximum size (fourteen to sixteen), relative to the task condition (which started at twenty and grew to twenty-five). This suggests that the cognitive demands of performing a task generally require recruitment of more regions into whatever system is processing the information.

**Figure 1:**
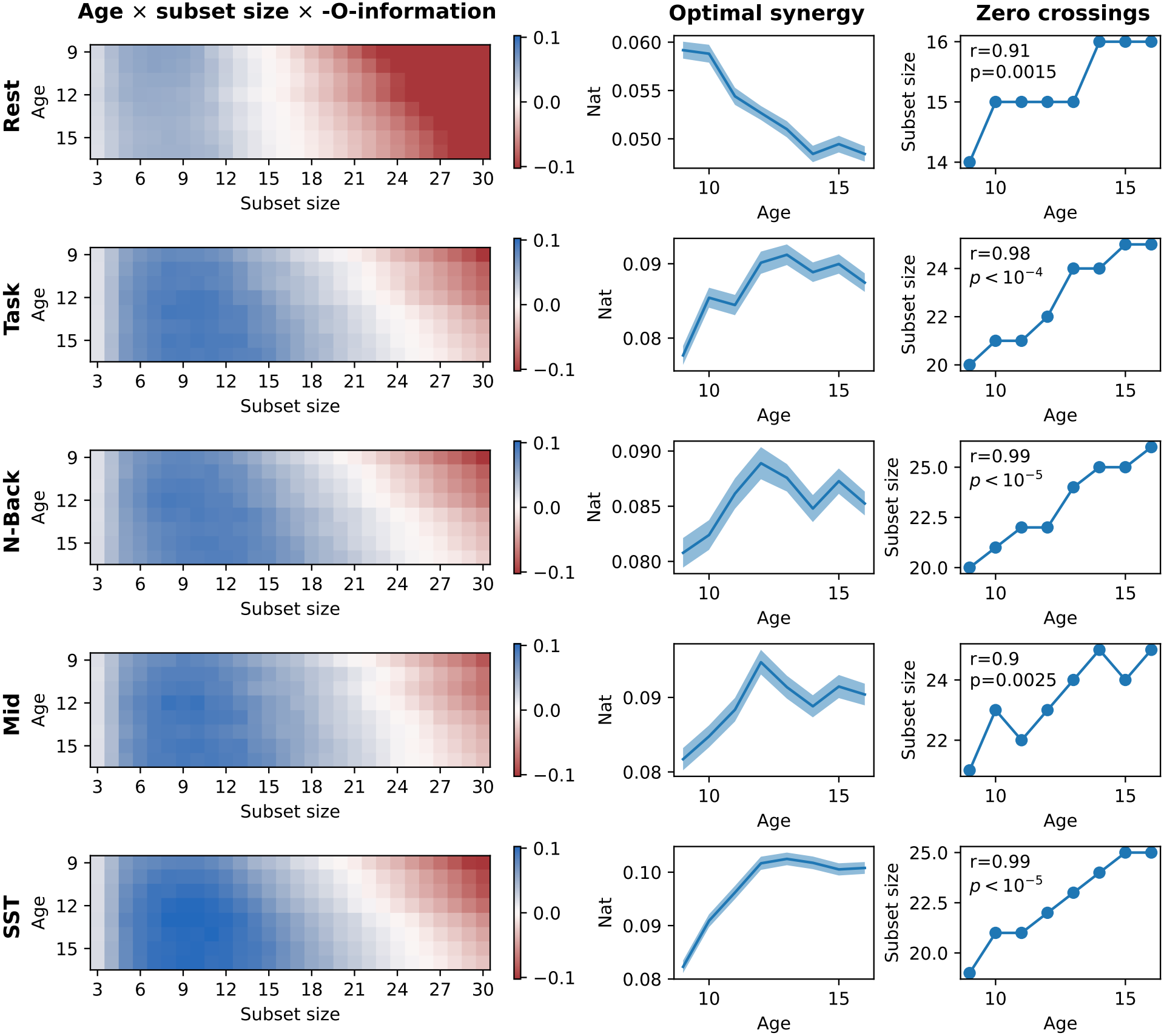
Changes in maximal synergy and zero-crossing over age and tasks. **Left column:** Heatmaps for rest, aggregate task, and the three tasks independently. Every square corresponds to an age and a subset size explored by simulated annealing, and is colored according to the average optimal negative O-information returned by the optimization (blue: synergy, red: redundancy). **Middle column:** For each state (rest, aggregate task, three separate tasks), we plot age versus the optimal negative O-information. Note how, for the resting state (top), the optimal synergy consistently decreases until approximately age fourteen, while tasks (both aggregate and specific) show a growth phase until approximately age thirteen, followed by a plateau. **Right column:** For each of the conditions, this column shows the subset size where the simulated annealing curve crosses zero (corresponding to the white square in the leftmost column). For all conditions, age was associated with an increase in the size of the largest synergy-dominated subsystem.

Closer analysis revealed further distinctions between rest and task states. We found differences in the maximum synergy that could be extracted (Kruskal-Wallis ANOVA: H=6430, p*<* 10^*−*50^): the resting state condition had the lowest negative O-information (0.052±0.028 nat), followed by the N-back task (0.084±0.043 nat), the MID task (0.088 ± 0.050 nat), and the SST task had the highest synergy (0.097 ± 0.040 nat). The aggregate task condition fell within the range of the individual tasks (0.086 ± 0.045 nat). For visualization, see Fig. 2C. Consistent with prior work [22], we found that synergy peaked at ensembles of between eight and ten regions. The rest condition had the smallest optimal size (eight regions), while the task conditions had optimal sizes of nine or ten (MID: nine, N-back, SST, and aggregate task: ten; see Fig. 2D).

**Figure 2:**
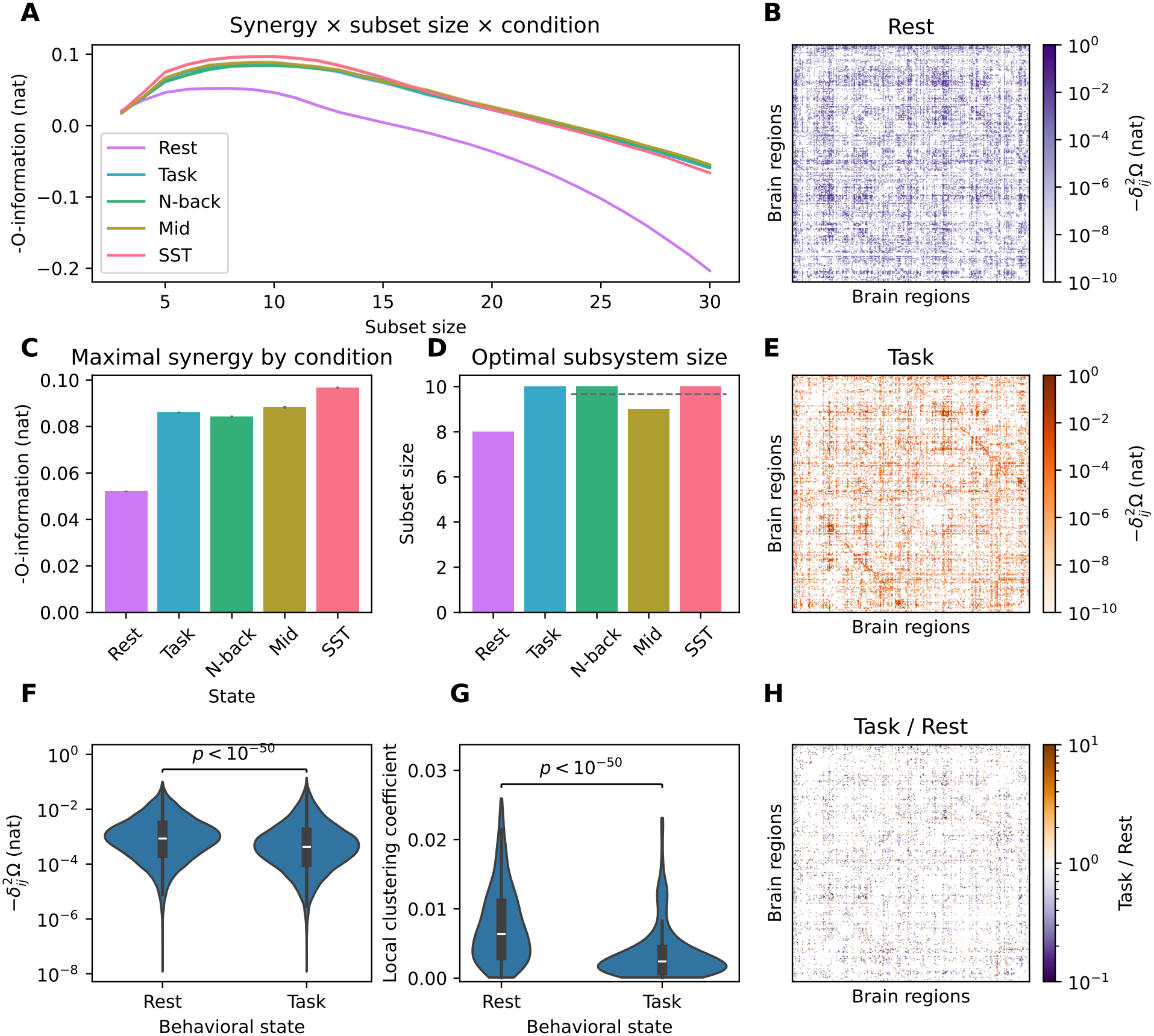
Synergistic information differs between rest and task states. **A.** Simulated annealing curves for the five behavioral conditions (rest, aggregate task, N-back, MID, and SST). On the x-axis is the subset size (i.e. the number of unique brain regions in an ensemble) and on the y-axis is the average negative O-information for all optimal ensembles of a given size. Note that the task curves cluster, while the rest curve is significantly reduced. Error bars are ±1 SEM. **B**,**E**. Pairwise functional connectivity matrices for rest and the aggregate task condition computed using the second-order gradients of the O-information (Eq. 6, [50, 51]). Scales in nats are the same range for both. Only synergistic edges 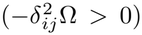 are shown. **C**. The maximal synergy achieved for each state (corresponding to the peaks of the curve in plot A). Grey error bars are ± 1 SEM. It is clear that the rest condition has significantly lower synergy than any of the task conditions. **D**. The optimal subsystem size for each of the five conditions. The dotted grey line is the average size for the three individual task conditions (approximately 10 regions). **F**. Violin plots of the synergistic edges of the functional connectivity networks (negative second-order gradient) for rest and task, on a logarithmic scale. Despite the global increase in synergy during task (plots A and C), the task state is associated with significantly weaker pairwise synergistic edges (*p <* 10^*−*50^, computed over all edges). **G**. The difference in local clustering coefficient over all nodes for rest and task states. The rest condition was associated with significantly greater clustering (*p <* 10^*−*50^), indicating a topological restructuring of the global patterns of higher-order information flow. **H**. The ratio of the task and rest matrices shown in plots B and E. A more orange value indicates that, for that edge, synergy was higher in the task condition, while more purple indicates that synergy was greater in the rest condition.

When we considered the distribution of second-order gradients of negative O-information [50, 51], we found that there were clear differences in how synergy is distributed over the functional connectivity network (see Fig. 2B and E). Surprisingly, given the global increase in synergy during task, the intensity of the synergistic edges was lower in the task condition than the rest condition (Wilcoxon signed-rank test, W=66,522,381, p*<* 10^*−*50^), with the rest condition showing 0.00077 ± 0.0034 nat, while the task condition showed 0.00043 ± 0.0029 nat (see Fig. 2F). In other words, while the task states have more synergy overall, the average pairwise synergistic edge is weaker. As we show below (Sec. 3.3), this is a more complicated story, as the average gradient in an ensemble can obscure a high degree of heterogeneity in how an ensemble depends on particular elements (or pairs of elements). The ratio of the task and rest matrices demonstrates that there are distributions of synergistic edges that dominate in the rest condition and others that dominate in the task condition (Fig. 2H). Future work exploring the structure of these networks, and how they overlap with existing functional networks, may reveal insights into the spatial organization of higher-order information processing in tasks.

Finally, we found significant differences in the global topology of the rest and task functional networks. The resting state had a significantly higher average local clustering coefficient (0.0077 ± 0.0054, Wilcoxon signed-rank test: W=1,236, p*<* 10^*−*50^) than the task condition (0.0035 ± 0.0038). For visualization, see Figure 2G.

### 3.2 Participation of individual brain regions in synergy-dominated subsystems

To better understand how synergistic dependencies are distributed over the cortex, we counted how many times a given brain region was selected to participate in an optimally synergistic subsystem with nine elements. We only included those regions that were selected more times than would be expected by chance (see Materials and Methods for a description of the binomial null model). For visualization, see Figure 3. In the resting state, 65 regions were selected more often than would be expected by chance, and in the task state, 64 regions were, with considerable overlap between the two (44 regions were significantly enriched in both states). Both hemispheres were similarly represented in both states (rest: 28 of 161 left-hemisphere regions vs. 37 of 172 right-hemisphere regions, Fisher’s exact test, p=0.41; task: 29 vs. 35, p=0.68).

**Figure 3:**
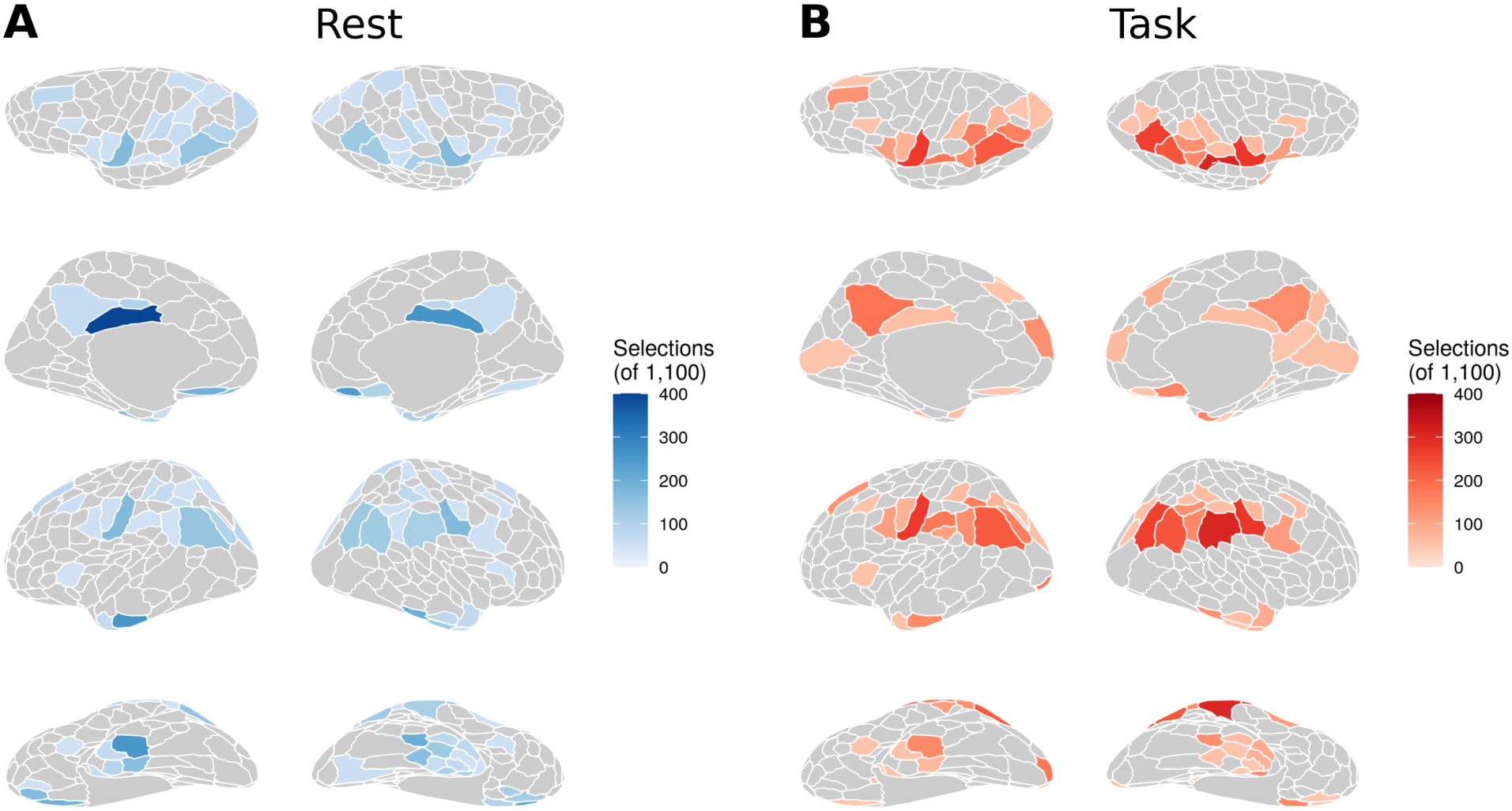
Participation in optimally synergistic subsystems in rest and task conditions. **A:** Following [22], the number of times each brain region in the Gordon atlas was selected by the simulated annealing algorithm to appear in an ensemble of size nine during resting state, averaged over all ages. Regions are only colored if they were selected more than would be expected by chance. **B:** The number of times each brain region participated in an optimally synergistic subsystem of size nine during the task condition. As with A, regions are only colored if they appeared more than would be expected by chance.

During rest, the most frequently selected regions were in medial parietal cortex, while during task, the share of selections falling in task-positive systems (the cingulo-opercular, dorsal attention, fronto-parietal, ventral attention, and salience networks) more than doubled (from 13% to 29%), led by cingulo-opercular and somatomotor regions. However, regions of the default mode network remained among the most frequently selected during task (four of the seven most frequently selected regions), suggesting that the synergistic scaffold during task draws on both sides of the canonical task-positive/task-negative divide. This would be consistent with prior work, which found that synergistic ensembles tended to exist between (rather than within) established functional connectivity networks [22, 23].

### 3.3 Synergistic ensembles are organized around a small core of keystone regions

To understand how synergy depends on the members of individual ensembles, we examined the first-order gradients of each optimal ensemble (see Materials and Methods). In both states, the synergy of each ensemble was largely dependent on a small number of participating elements: across ensembles, removing the single most important member (the keystone) ablated on average 0.045 ± 0.029 nat of synergy during rest and 0.073 ± 0.043 nat during task, or 89% and 86% of the average synergy of an ensemble (0.051 ± 0.030 nat and 0.085 ± 0.044 nat, respectively). Removing the second-most important member removed on average 83% and 81% of the average synergy, respectively. On average, an ensemble contained three regions whose individual removal would destroy more than half of its synergy (rest: 3.2 ±0.9; task: 3.1 ±0.9). This suggests that the synergistic scaffold of overlapping subsystems is not entirely diffuse or decentralized, but rather, that individual subsystems are organized around central cores—although those cores can vary ensemble-to-ensemble.

Over all ages, average first-order gradients were larger during task than during rest (task: 0.029 ± 0.039 nat, rest: 0.018 ± 0.025 nat; Wilcoxon signed-rank test across ages, p=0.008). What differed between states was which regions played the keystone role. During rest, the keystone role was spread over many different regions (on average 140 distinct keystone regions per age, with an entropy of 6.0 bits), while during task, it was concentrated in a much smaller set of regions (72 distinct keystones, with an entropy of 4.5 bits, p=0.008). The ten most common keystones accounted for 41% of all ensembles during rest, but 72% during task. Surprisingly, we found that it was quite common for ensembles to have not just one keystone region, but two, the removal of any single one of which destroyed most of the synergy. Defining the keystones of each ensemble as every member whose removal would destroy more than 75% of its synergy gave the same result (keystone entropy: rest 6.1 bits, task 4.3 bits; lower in task at all eight ages, p=0.008).

Interestingly, the leading keystone regions were largely the same in both states—ventral somatomotor (mouth regions and several regions of the default mode network—but during task, the ensembles were built around them far more consistently (a single ventral somatomotor region was the keystone in 16% of all task ensembles, compared to 7% during rest).

The same was true of the second-order gradients. Pairwise synergy was larger during task than during rest over all ages (task: 0.0073 ± 0.0050 nat, rest: 0.0046 ± 0.0037 nat; larger in task at all eight ages, p=0.008). The strongest synergistic pair accounted for a large fraction of the total synergy of the ensemble (on average, 86% during rest, and 83% during task), and in more than 90% of ensembles in both states, it included the keystone region. As with the keystone regions, the strongest synergistic pairs were drawn from a much smaller set of pairs during task than during rest (entropy of the strongest pairs: task 5.2 bits, rest 7.2 bits; the ten most common pairs accounted for 60% of task ensembles but 37% of rest ensembles, p=0.008). This may explain the lower clustering of the averaged task network (Fig. 2G): averaging over many ensembles organized around a small number of hubs produces a network with a more “hub-and-spoke” structure, and correspondingly fewer closed triangles.

The keystone regions also changed over the course of adolescence (Fig. 4). In both states, the distribution of keystones drifted progressively with age: the divergence between the keystone distributions of two ages grew with the difference in their ages (Spearman’s *ρ* = 0.90 in both rest and task, permutation test, p=0.0002 for both), from 0.076 ± 0.009 bits (rest) and 0.043 ± 0.008 bits (task) for consecutive years, to 0.16 bits and 0.19 bits for the one pair of ages seven years apart (Fig. 4C). During task, the keystone role also became increasingly concentrated with age, with the keystone entropy falling from 5.05 bits (bootstrap 95% CI [4.94, 5.17]) at age nine to 4.34 bits ([4.25, 4.44]) at age sixteen (Spearman’s *ρ* = *−*0.86, p=0.007), while during rest, there was no such trend (*ρ* = *−*0.17, p=0.69; Fig. 4A). The same pattern held when the keystones were defined by the 75% threshold (task: *ρ* = *−*0.76, p=0.028; rest: *ρ* = *−*0.36, p=0.39). The narrowing during task is clearly visible on the cortex (Fig. 5): during rest, the keystone role was spread thinly over much of the cortex at every age (136 to 143 regions served as a keystone at least once), while during task, it collapsed with age onto a small number of regions in lateral parietal cortex, the posterior cingulate and medial parietal cortex, and ventral somatomotor cortex (from 95 regions at age nine to 56 at age sixteen). In contrast, the divergence between the rest and task keystone distributions did not change monotonically with age (*ρ* = 0.48, p=0.23; Fig. 4B). Instead, the rest and task keystones diverged from age nine to age twelve, plateaued until age fifteen, and then partly re-converged at age sixteen (although they remained more divergent than at age nine).

**Figure 4:**
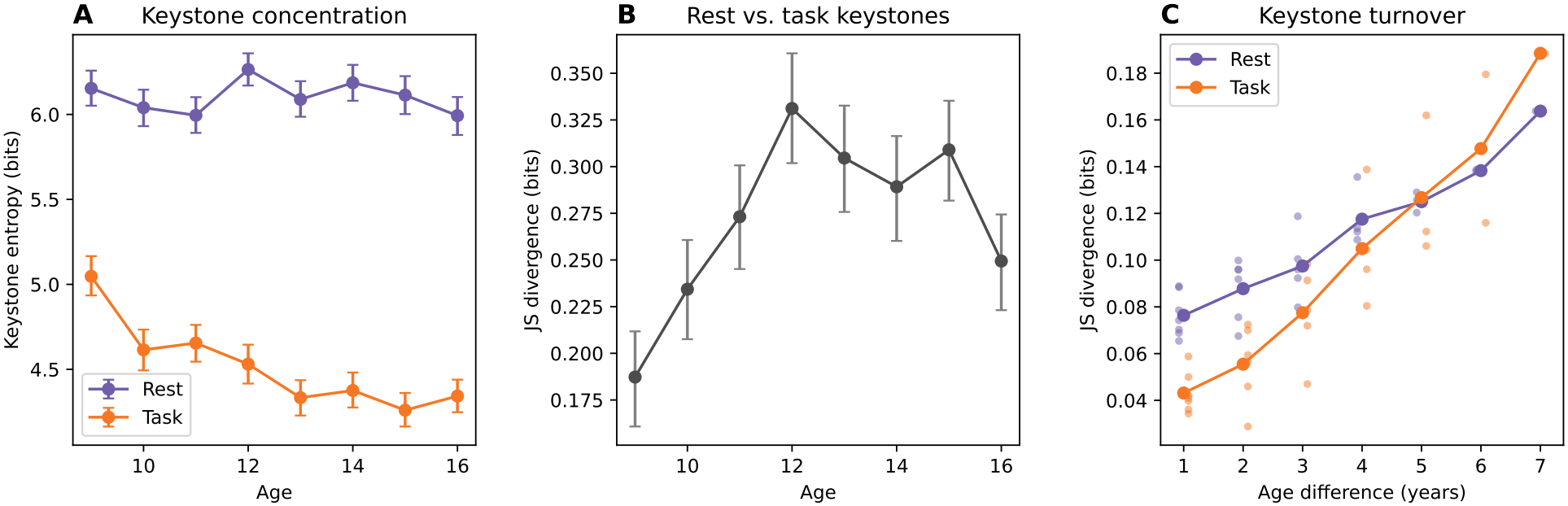
Keystone regions over adolescence. **A:** The entropy of the distribution of keystone regions at each age, for rest and the aggregate task condition (error bars are bootstrap 95% confidence intervals). During task, the keystone role became increasingly concentrated in fewer regions with age, while during rest, it did not change. **B:** The Jensen-Shannon divergence between the rest and task keystone distributions at each age. **C:** The Jensen-Shannon divergence between the keystone distributions of every pair of ages, as a function of their age difference. Small points are individual pairs of ages, and large points are the average for each age difference. In both states, the keystone distributions diverged progressively with age.

**Figure 5:**
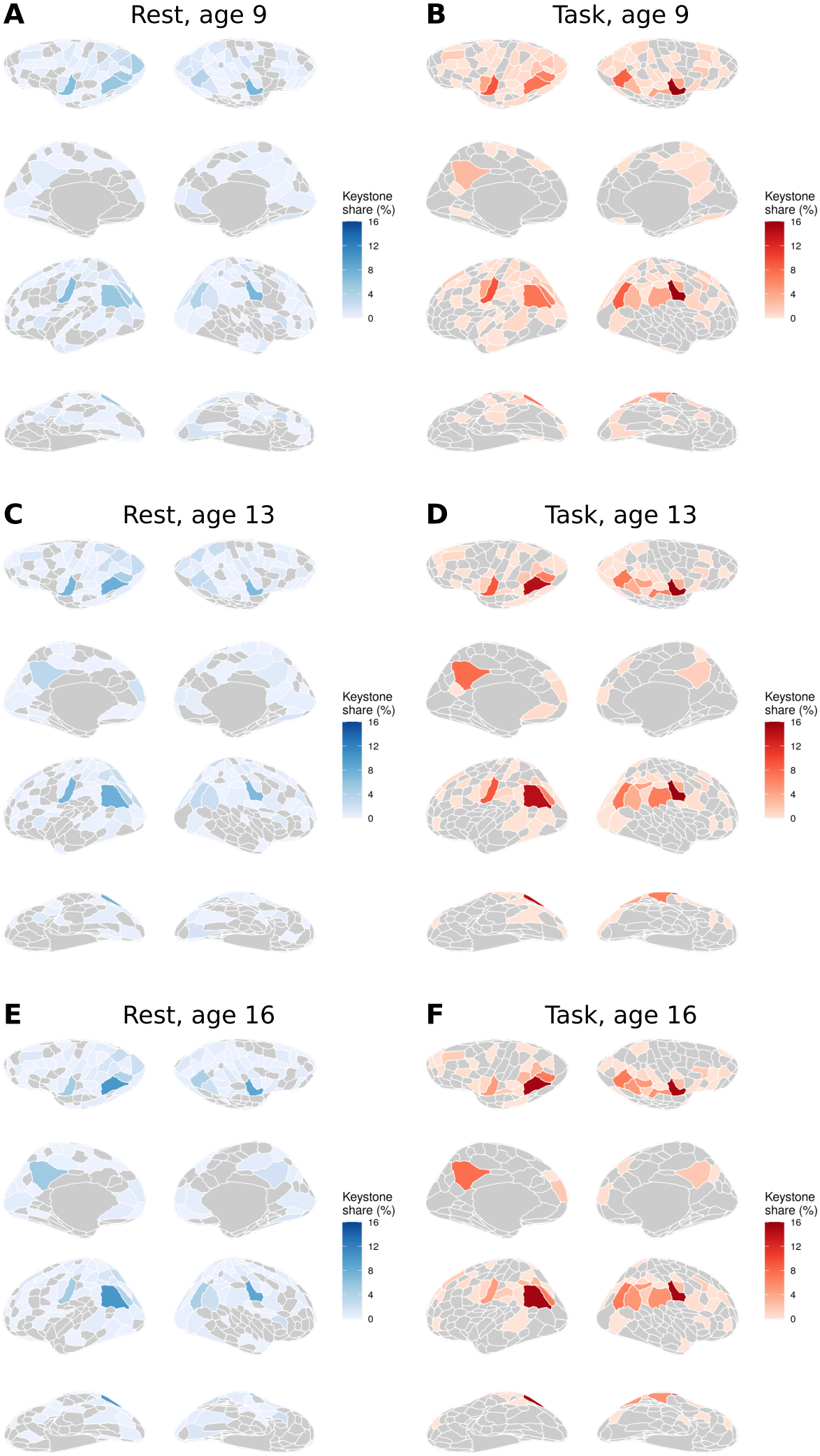
Keystone regions on the cortex over adolescence. The percentage of the 1,100 optimal ensembles in which each brain region was the keystone, for rest (left column) and the aggregate task condition (right column), at ages nine (**A, B**), thirteen (**C, D**), and sixteen (**E, F**). Grey regions were never a keystone. The color scale is the same in every panel.

### 3.4 Keystone regions over the Mesulam hierarchy

Finally, to see whether the keystone regions respect the large-scale hierarchical organization of the cortex, we mapped all 333 brain regions onto the four cortical zones proposed by Mesulam [53] (idiotypic, unimodal, heteromodal, and paralimbic; see Materials and Methods), and asked where the keystone regions appeared (Fig. 6). Heteromodal association cortex held the largest share of keystone roles in both states (rest: 49%, task: 60%, compared to just 36% of parcels), followed by idiotypic cortex (rest: 26%, task: 32%, compared to 18% of parcels). In contrast, unimodal cortex (rest: 19%, task: 6%, compared to 25% of parcels) and especially paralimbic cortex (rest: 6%, task: 2%, compared to 21% of parcels) were under-represented (Fig. 6A). Since the keystone roles are concentrated in a small number of regions, however, these zone-level shares did not differ significantly from what would be expected under the spin null (all *p*_*FDR*_ *>* 0.41). The per-region keystone share differed between zones during rest (Kruskal-Wallis ANOVA: H=45.9, *p*_*spin*_ = 0.015), and trended towards a difference during task (H=34.4, *p*_*spin*_ = 0.052). The most robust association was a positive correlation between the keystone share of a region and the fraction of that region lying in heteromodal cortex (rest: *ρ* = 0.27, *p*_*FDR*_ = 0.014; task: *ρ* = 0.24, *p*_*FDR*_ = 0.012); the correlations with the other zones did not survive the spin test (all *p*_*spin*_ *>* 0.30). The change from rest to task did not differ between zones (H=17.7, *p*_*spin*_ = 0.22), and was not correlated with the fraction of any zone (all *p*_*spin*_ *>* 0.24). Notably, the paralimbic zone almost never provided the keystone of an ensemble: these regions appear to participate in synergistic ensembles as peripheral members, rather than as part of their critical core.

**Figure 6:**
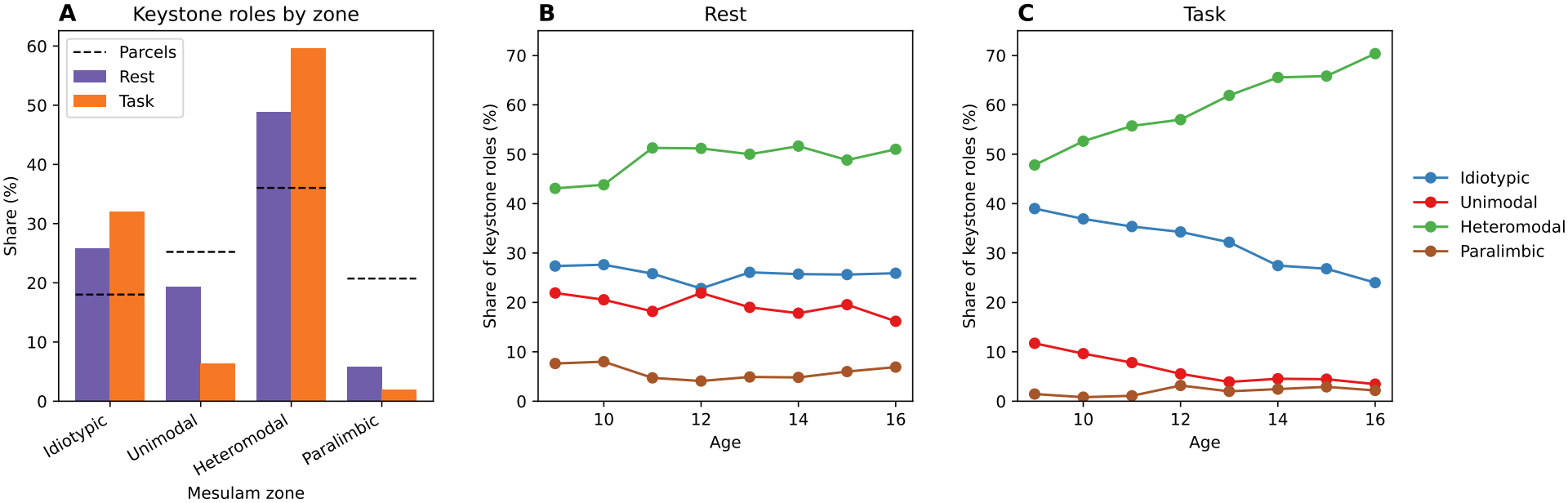
Keystone regions over the Mesulam hierarchy. **A:** The share of all keystone roles (pooled over ages) held by each Mesulam zone during rest and task, compared to the share of parcels in each zone (dashed lines). **B, C:** The share of keystone roles held by each zone at each age, during rest (B) and task (C). During task, the keystone role shifted progressively from idiotypic towards heteromodal cortex with age.

The distribution of keystone roles over the hierarchy also changed over the course of adolescence (Fig. 6B-C). During task, the keystone role shifted progressively from idiotypic towards heteromodal cortex: the share of keystone roles held by heteromodal cortex rose from 48% at age nine to 70% at age sixteen (*ρ* = 1.00, p*<* 0.001), while the share held by idiotypic cortex fell from 39% to 24% (*ρ* = *−*1.00, p*<* 0.001), and the share held by unimodal cortex fell from 12% to 3% (*ρ* = *−*0.93, p=0.001); paralimbic cortex remained rare throughout (1-3%, *ρ* = 0.62, p=0.10). During rest, the zone shares were largely stable, with only a modest decline in unimodal cortex (from 22% to 16%, *ρ* = *−*0.71, p=0.047). These *p*-values are not corrected for the four zones tested.

## 4 Discussion

In this paper, we have explored how the distribution of higher-order synergistic dependencies in the human brain varies over the course of adolescent development and during different cognitive states (rest vs. task). We discovered evidence suggesting that the presence of synergistic information is related to the cognitive demands of task completion, as well as evidence that the organization of higher-order dependencies changes with age. We found that, during any task performance, the maximum synergy increased (Fig. 2C), as did the number of brain regions recruited into optimally synergistic ensembles (Fig. 2D). This is consistent both with prior animal literature, and with studies of artificially intelligent systems. In macaques, cognitively demanding tasks (e.g. symbol recognition, memory) were associated with comparatively synergy-dominated patterns of neural activity, compared to motor tasks [57], and in rodents, neuronal synergy was increased during correct trials of an auditory discrimination task [58]. In artificial neural networks, synergistic information has been associated with multimodal information integration during training [35], and time-series forecasting [36]. Large language models have been found to have a “synergistic core” of artificial neurons, which, when lesioned, markedly degrades performance [37]. Collectively, all of these results point to a clear link between synergistic information integration and behaviorally relevant, cognitively intensive task performance in humans, animals, and artificial intelligences. Future work using more fine-grained analyses of the many conditions tracked by the ABCD dataset will deepen our understanding of these relationships.

A natural next question is: why?

The mathematics of measures like the O-information is well-defined for abstract random variables, but it is less intuitively obvious what the presence (or absence) of synergy means for the brain in particular, or why it should be linked to cognition. One possible interpretation comes from recent work showing that synergistic information appears to be a statistical fingerprint of a causal collider [59–62]. When part of a complex system (e.g. a neuron, brain region, or individual) “listens to” multiple other elements of the system, and accounts for all incoming information when deciding its state, it can be modeled as a collider in a causal directed acyclic graph, and such configurations are generally synergy-dominated. In a cognitively demanding task such as the N-back task or the SST, a decision must be made based on multiple incoming streams of information (sensory information, updating memory, etc.), and so it may be that the increased synergistic information observed during these tasks reflects the reorganization of the neural architecture towards a more active collider-like configuration. This is supported by the finding that synergy-dominated subsystems often depend on one or two keystone regions that account for 70% of the overall synergy. In this idealized case of a collider with independent inputs, the target would form the single keystone element which, when removed, causes the system to disintegrate. The increase in synergistic information, then, may reflect a reorganization of brain activity towards a more computationally intensive mode of information processing. This would be consistent with the finding that the size of the largest synergy-dominated ensembles increases over the course of adolescence, in both rest and task. During the teenage years, a number of complex cognitive capacities come on-line [3], which may be reflected in an increased capacity for synergistic information integration.

The differences between rest states and task states are consistent with a large prior literature describing differential organization of brain functional networks in the two states. Of particular interest is our observation that the task state was associated with a reduced set of keystone regions compared to the rest state. This difference may suggest that the cognitive demands from tasks recruit a consistent set of integrative hubs, around which many different synergistic ensembles are organized, whereas during rest, synergistic integration is more decentralized and spread over many different regions. This diffuseness during rest may provide flexibility, allowing the brain to rapidly reorganize to meet unexpected demands from the environment.

We also observed that keystone regions tended to reorganize throughout adolescence. In both rest and task, the set of regions playing the keystone role changed over time, and during task, it became increasingly concentrated in a smaller number of regions. This is reminiscent of prior work in infant brain development, which found that the scaffold of synergistic interactions reorganizes during early development [29], and suggests that this reorganization continues well into adolescence.

Consistent with the hypothesis that heteromodal association cortex is where information from many different sources is integrated, the keystones of synergistic ensembles were most robustly associated with heteromodal cortex. This is also consistent with prior work from Luppi et al., who found that synergistic interactions were concentrated in higher-order association areas [63]. Over the course of adolescence, during task, the keystone role shifted progressively away from idiotypic cortex and towards heteromodal cortex, consistent with the protracted development of association cortex, and of the higher-order cognitive capacities that depend on it, during the teenage years [3].

This work represents the first study to date to explore synergistic information contained in patterns of functional connectivity across a wide adolescent age range. However, there are several limitations that should be acknowledged. First, all analyses were done on aggregate data, and therefore do not capture individual differences. For consistency with prior work [22, 23, 39], BOLD signal from all subjects within a condition were aggregated. This was a deliberate choice, since very large amounts of data are required to reliably estimate very high-dimensional probability distributions, even with parametric Gaussian assumptions. Another issue is a limitation with the O-information itself: it provides only a measure of synergy/redundancy dominance, rather than a direct measure of synergy itself. Recently, Pope et al. showed that this dominance pattern can obscure surprising features [39], so further exploration with a larger battery of measures of higher-order integration may provide further insights. Additionally, future work is needed to disentangle redundant and synergistic interactions, with measures such as the partial information decomposition [26] scaling too poorly to be useful in optimization contexts. Other measures, such as the dual total correlation [64], may be useful here. Additionally, the O-information itself has some built-in biases that can be corrected using a recently proposed null model from Liardi et al. [65]. Unfortunately, this null model is difficult to build into into the simulated annealing algorithm, as it would vastly expand the required run-time. Further work is needed to integrate efficient null-model correction into the high-dimensional search algorithm.

This work generates several opportunities for future study. We have shown that simulated annealing is a useful approach for efficiently searching through the high-dimensional space of possible higher-order interactions in large neural datasets [22, 29, 39], and the O-information is clearly sensitive to reasonably subtle distinctions (e.g. rest vs. task states), not just gross perturbations such as loss of consciousness. Natural next steps are to explore the large space of clinical, developmental, and psychiatric differences as they relate to observable differences in higher-order interactions. Recent work looking at autism spectrum disorder [66] and neurodegeneration [34] also shows that this is a promising avenue. By creating a standardized analytical toolkit, we hope to accelerate the study of higher-order interactions in brain data in the coming years.

## 5 Conclusions

In this study, we have shown that information-theoretic measures of synergistic information integration are sensitive to both subtle changes in cognitive state (rest versus task) and to the global changes in brain organization that occur over adolescent development. Synergistic information is increased during task states relative to rest, suggesting a link between synergy and the information-processing demands of intensive cognition. Synergistic information is not uniformly distributed over the cortex: synergy-dominated ensembles tend to hinge on a few keystone regions, and these regions are most robustly found within the heteromodal association cortex. Collectively, these results indicate that higher-order information theory, and the study of synergistic information in particular, may provide novel insights into the computational underpinnings of complex cognitive processes.

## Supplementary Material

**Figure S1:**
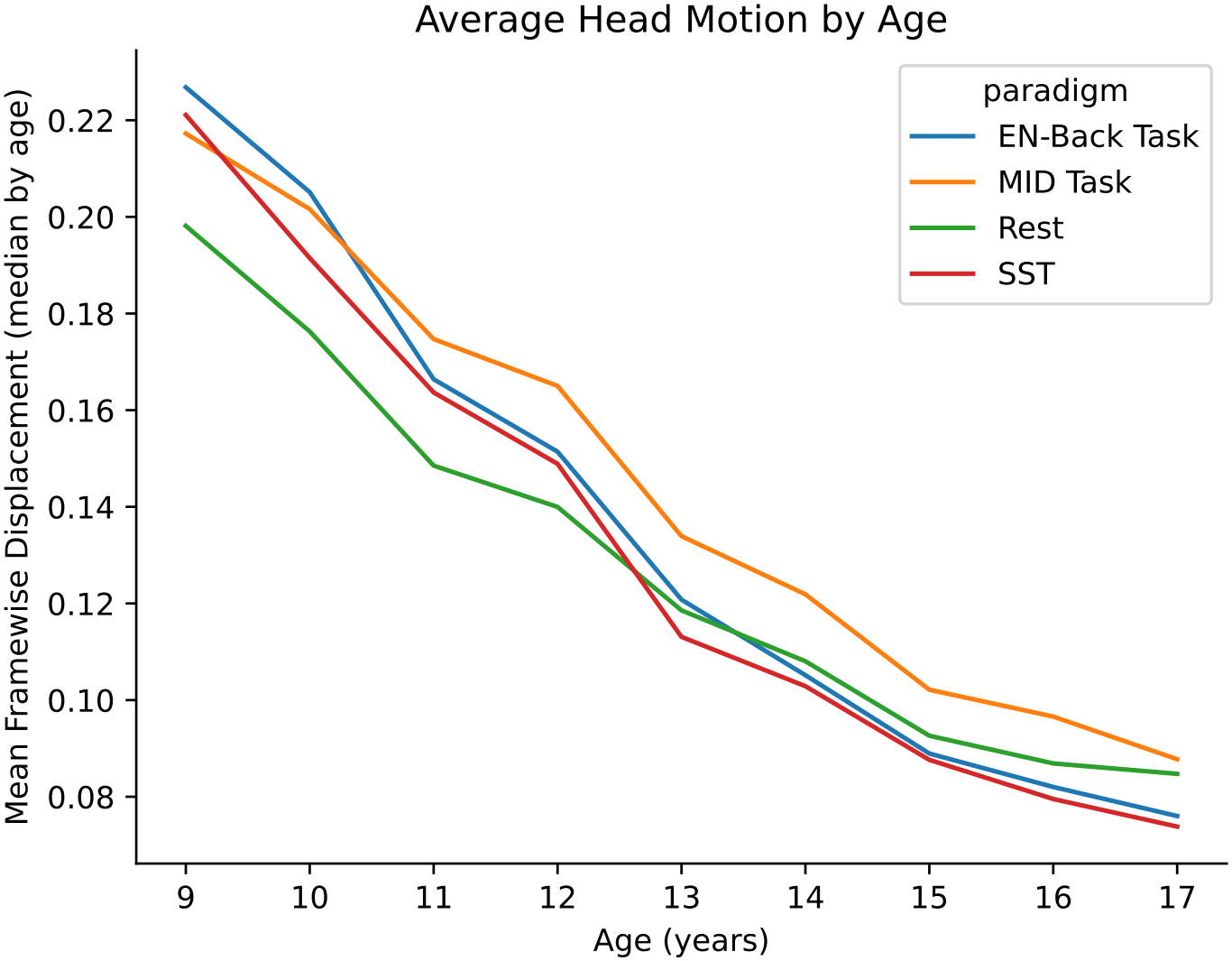
In-scanner head motion by age and imaging paradigm. Mean framewise displacement for the three fMRI tasks (EN-Back, MID, and SST) and resting-state scans, summarized as the median across scans at each integer age within each paradigm.

